# A High-Resolution Pulse-Echo Ultrasound Tomography System for Volumetric Breast Imaging

**DOI:** 10.64898/2026.12.16.774287

**Authors:** Minho Song, Yutong Guo, Ning Lu, Josquin Foiret, Steven Poplack, Katherine W. Ferrara

**Affiliations:** Molecular Imaging Program at Stanford (MIPS), Department of Radiology, Stanford Medicine, Stanford, CA, USA

## Abstract

Advances in graphics processing units (GPU) and ultrasound technology now provide the potential to implement advanced processing methods that improve image quality by estimating patient and regionally-specific parameters and integrating these parameters in beamformation. Such improvements are particularly important in breast imaging where alternatives to mammography and MRI are desirable. Here, we present a pulse-echo breast imaging system, combining a programmable GPU-based platform and a 1024-element, 2.5-MHz half-ring array with U-shaped coupling gel and automated elevational scanning, for upright imaging. This configuration enables wide-field volumetric imaging without full water-bath immersion or transmission-based inversion. A unique processing pipeline then combines sparse diverging-wave synthetic-aperture acquisition, RF-domain reverberation suppression, and sound speed estimation to inform and improve beamformation. Sound-speed-corrected beamforming yielded an orientation-averaged in-plane full-width-at-half-maximum resolution of 0.238 ± 0.058 mm across wire targets. In summary, combining a large-aperture, high-channel-count half-ring array with personalized, tissue specific beamforming, the system achieves submillimeter resolution and captures the full breast cross section in a minimally-compressed geometry. Whole-breast volumes were acquired within seconds, enabling three-dimensional reconstruction of normal and altered architecture and echogenicity and comparisons with magnetic resonance imaging.

## INTRODUCTION

Breast cancer is one of the most common malignancies in women and a leading cause of cancer-related mortality^1^. Because survival depends strongly on stage at diagnosis, early detection is critical^2^. Mammography is the foundation of population-based screening, but both its diagnostic performance and the patient experience are constrained by the physics and mechanics of X-ray projection imaging. First, mammography uses ionizing radiation, so the cumulative dose from repeated examinations entails nonzero risk of radiation-induced cancer^3^. Second, because a projection image superimposes all tissue along each ray path, overlapping fibroglandular tissue in dense breasts can mask underlying lesions and reduce sensitivity^4,5^. While digital breast tomosynthesis improves cancer detection overall, there is no additional benefit in the subset of women with extremely dense breast composition^6^. Third, mammography requires firm compression between plates to reduce breast thickness and improve image quality. This compression can cause discomfort or pain^7^, and the breast is imaged in a mechanically deformed configuration. Magnetic resonance imaging (MRI) is increasingly applied in screening of women with elevated risk of breast cancer; however, MRI is costly and the standard technique for breast imaging (dynamic contrast-enhanced magnetic resonance imaging (DCE-MRI)) requires the injection of intravenous contrast agents that have risks^8–10^. These limitations motivate the development of low-cost radiation-free breast imaging that performs well in dense breasts.

Ultrasound imaging is an established supplemental modality for breast cancer screening, particularly in women with dense breast tissue^11,12^. Unlike mammography, ultrasound does not rely on ionizing radiation, and because its contrast arises from local acoustic impedance variations rather than cumulative X-ray attenuation, it is less affected by tissue density^13^. Evaluation of lesion morphology, margins and internal structure can aid differentiation of benign and malignant breast findings. Tomographic ultrasound geometries provide acoustic access around the breast and enables cross-sectional imaging^14,15^. Transmission ultrasound computed tomography (USCT) further extends this concept by reconstructing quantitative acoustic-property maps^16,17^ by tomographic inversion^18,19^. Such methods typically require iterative optimization and remain computationally demanding for high-resolution three-dimensional imaging^18,20^. Further, many breast USCT systems rely on prone positioning with the breast immersed in a water-filled scanning chamber to establish circumferential acoustic coupling^17,21^ and such positioning reduces the clinical impact.

Handheld ultrasound provides flexible, real-time assessment, but its coverage and reproducibility depend on operator skill, and the small aperture of conventional linear arrays limits angular diversity and field of view. Automated breast ultrasound (ABUS) improves acquisition standardization and enables volumetric whole-breast scanning^22^, and increases cancer detection when used as supplemental imaging in women with dense breasts^23,24^. However, ABUS relies on one-sided, contact-based acoustic coupling^25^, which deforms the tissue and complicates spatial correspondence with imaging acquired in other configurations. Consequently, neither approach readily provides cross-sectional images of the breast within a posture-specific, minimally-compressed geometry that is comparable with other modalities.

In addition, for commercial pulse-echo ultrasound systems, sound speed variations have long been recognized as a source of phase aberration that degrades breast ultrasound image quality^26^. Such systems are widely used but have not accounted for the diversity in the speed-of-sound across tissue components, and sound speed estimation and aberration correction remain an active area of research in breast ultrasound^27^. Although these methods have demonstrated improvements in spatial resolution and image contrast, integration with advanced hardware that enables high dynamic range data acquisition and rapid volumetric scanning is required for clinical utility.

Our strategy is to design a breast imaging system around pulse-echo imaging: retaining broad angular acoustic access and volumetric acquisition, while replacing full immersion with other coupling methods. We set out to build upon large-aperture, high-channel-count pulse-echo ultrasound^28,29^, and to use the power of graphics processing units (GPU)-based processing to personalize breast imaging. We leverage the rapid acquisition of large, radiofrequency (RF) datasets to estimate the speed of sound within the individual and across spatial regions and use these personalized estimates in phantom and human studies. A sparse diverging-wave synthetic-aperture (DWSA) sequence and customized beamforming create images directly, without transmission-based inversion. In a representative human participant, the system acquired a 45-mm elevational volume comprising 150 cross-sections in approximately 10 s and enabled three-dimensional visualization of internal echogenic breast architecture in a geometry that facilitates comparisons with MRI images.

## RESULTS

### Automated half-ring scanning enables upright volumetric breast imaging in a minimally-compressed geometry

We built the automated breast scanning system with a custom-designed large-aperture half-ring transducer array fabricated by Imasonic (Voray-sur-l’Ognon, France) and an acoustic coupling assembly for upright volumetric imaging (Fig. 1a, b). The 2.5-MHz array comprised 1024 elements distributed over a 20-cm diameter half-ring with half-wavelength pitch (Supplementary Fig. 1a). The 1024 elements are integrated with 1024 channels of electronics within four Verasonics Vantage NXT systems operating in floating point mode, each with 16-bit analog-to-digital converters and an integrated Nvidia GPU. The breast was positioned within a U-shaped, oil-based coupling gel, while a top coupling gel maintained acoustic contact under mild mechanical loading. A small volume of water (<100 mL) filled residual gaps between the breast and coupling gel, enabling acoustic coupling without full water-bath immersion (Supplementary Fig. 1c). A silicone acoustic lens positioned between the coupling gel and the array narrowed the elevational acoustic field, reducing the -3 dB beam width at 60-mm depth by nearly fourfold relative to the configuration without the lens, as measured with a hydrophone (Supplementary Fig. 2). Motorized elevational translation provided spatially indexed cross-sectional acquisition, allowing successive tomographic images to be assembled into a three-dimensional breast volume without manual probe sweeping.

**Figure 1.**
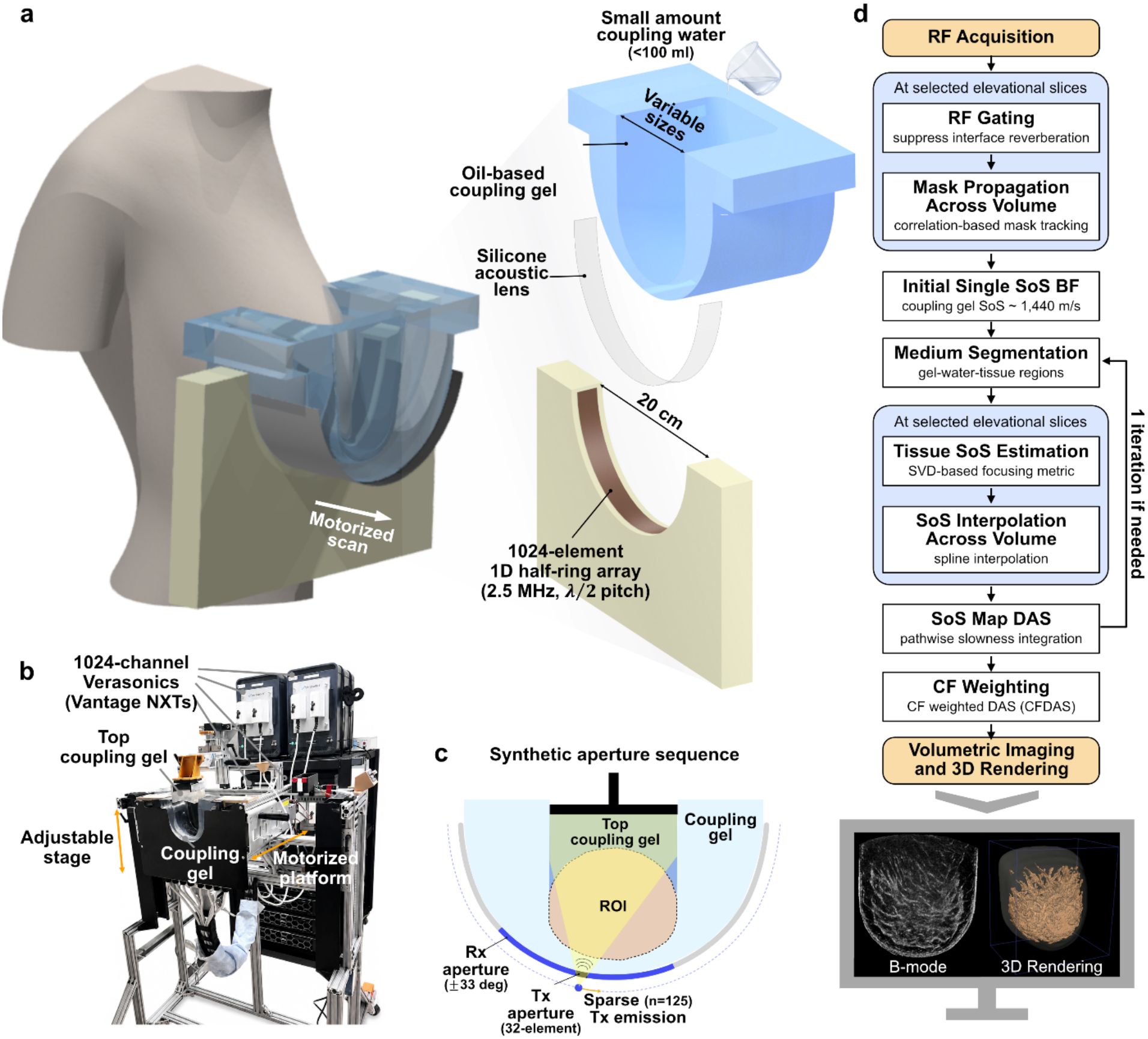
Half-ring imaging platform for upright volumetric breast imaging. (a) Schematic of the volumetric breast imaging setup and exploded view of the coupling gel, acoustic lens and 1024-element half-ring array. A small volume of water (<100 mL) is added to facilitate acoustic coupling between the gel and tissue. (b) Photograph of the human volumetric breast scan setup integrated with a 1024-channel acquisition system. (c) Schematic of the sparse diverging-wave synthetic-aperture imaging sequence, with the region of interest (ROI) indicated. (d) Flow chart for the image formation framework, including radiofrequency (RF) gating, estimation of tissue speed of sound (SoS), SoS-corrected delay-and-sum (DAS) reconstruction, coherence-factor (CF) weighting, and volumetric imaging.

**Figure 2.**
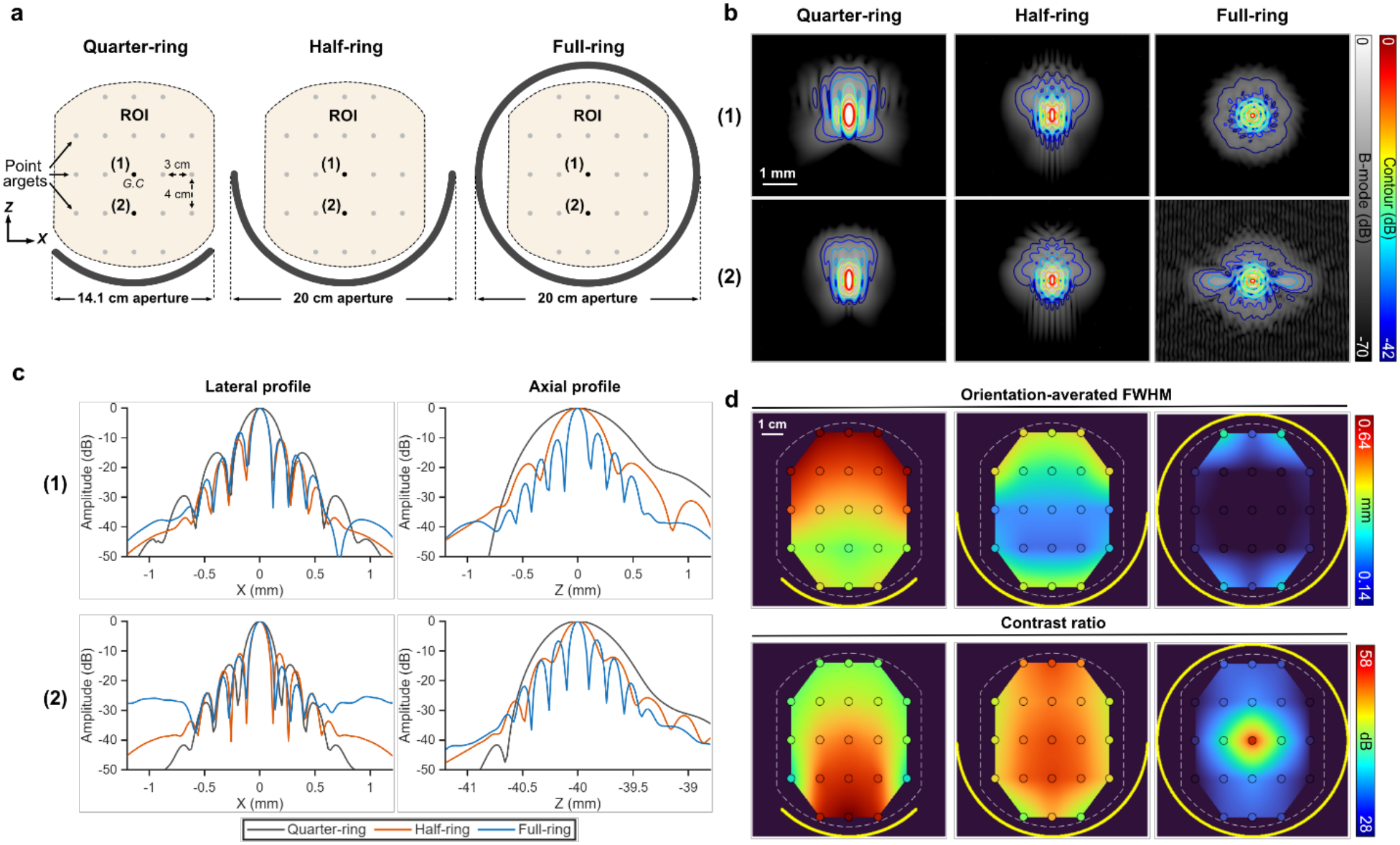
Resolution-contrast trade-offs across array geometries within a fixed 1024-element acquisition architecture. (a) Schematics of quarter-ring, half-ring and full-ring array configurations used for point-target simulations, with targets distributed across the imaging ROI. Simulations were performed under the system constraints of 1024 total elements, a 5.5° transmit aperture and a 66° receive aperture. With the transmit aperture fixed at 5.5°, 121, 125 and 128 emissions were used for the quarter, half, full-ring configurations, respectively, to uniformly sample each array from edge to edge. (b) Simulated point-spread functions at the two representative target locations for each array configuration, shown as normalized B-mode images with overlaid contour levels. (c) Corresponding lateral and axial amplitude profiles comparing the three array configurations. (d) Spatial maps of orientation-averaged full width at half maximum (FWHM) and contrast ratio across the ROI. Circular markers indicate the simulated point-target location, with values interpolated between sampled locations to generate the spatial maps.

Each cross-sectional image was acquired using a sparse DWSA sequence distributed across the half-ring array (Fig. 1c). Because the coupling gel’s geometry introduced strong interface echoes, predictable interface signals were suppressed in the RF domain before beamforming. RF gating masks were defined at selected elevational slices and propagated across the imaging volume using correlation-based mask tracking. To account for spatial variations in acoustic propagation, an initial reconstruction was used to delineate the coupling, water, and breast tissue regions. Building on the singular value decomposition (SVD) beamformer^30^, we introduce an SVD-derived phase error (SVDPE) metric that quantifies transmit-dependent phase dispersion for tissue sound-speed estimation. Tissue sound speed was estimated at selected elevational slices by minimizing this metric and interpolated across the volume. The resulting segmented sound speed map was used for time-of-flight calculations through path-wise slowness integration. Coherence-factor weighted delay-and-sum (CF-DAS) was then applied to generate the final cross-sectional images for volumetric reconstruction and three-dimensional visualization (Fig. 1d).

### The half-ring geometry balances spatial resolution and contrast across a breast-size field of view within a 1024-element acquisition architecture

To identify an array geometry suitable for breast scanning within the available 1024-element acquisition architecture, we performed in silico point-target simulations comparing quarter-ring, half-ring, and full-ring configurations (Fig. 2a). It is noted that the array geometric center (GC; target 1 in Fig. 2a) defines the in-plane origin (x = z = 0), with positive x directed rightward and positive z upward. Each configuration comprised 1024 elements, with the transmit and receive angular apertures fixed at 5.5° and 66°, respectively. Because the same number of elements was distributed over different angular extents, increasing array coverage also increased the element pitch, introducing a trade-off between angular coverage and spatial sampling: ∼λ/4 pitch for the quarter-ring, ∼ λ/2 pitch for the half-ring, and ∼λ pitch for the full-ring configurations. Twenty-one point targets were distributed throughout a region of interest (ROI) to evaluate spatial variations in imaging performance. Under the fixed transmit aperture constraint, 121, 125, and 128 transmit emissions were used for the quarter-ring, half-ring, and full-ring configurations, respectively, to uniformly sample each array from edge to edge. Because a comparable number of transmit emissions was distributed over progressively larger angular extents, the angular spacing between successive transmit locations also increased from the quarter-ring to the full-ring configuration.

Representative point-spread functions (PSFs) and corresponding lateral and axial profiles showed distinct performance among the three geometries (Fig. 2b,c). At the geometric center, the lateral and axial full width at half maximum (FWHM) values were 0.313 and 0.692 mm for the quarter-ring, 0.148 and 0.391 mm for the half-ring, and 0.136 and 0.138 mm for the full-ring configuration, respectively. At the target 40 mm below the geometric center (z = -40 mm), the corresponding values were 0.222 and 0.614 mm, 0.137 and 0.287 mm, and 0.158 and 0.124 mm. Across all 21 target locations, the mean orientation-averaged FWHM was 0.496 ± 0.100, 0.320 ± 0.094, and 0.178 ± 0.062 mm, whereas the corresponding mean contrast ratios were 46.69 ± 6.64, 48.56 ± 3.55, and 32.53 ± 5.95 dB for the quarter-, half-, and full-ring configurations, respectively (Fig. 2d). Relative to the quarter-ring, the half-ring reduced the mean FWHM by 35% without compromising contrast, whereas extending the geometry to a full ring further reduced the FWHM but decreased the mean contrast ratio by 16.0 dB relative to the half-ring. The quarter-ring maintained relatively high contrast near the array but showed poorer and more spatially varying resolution, whereas the full-ring provided narrow PSFs over much of the ROI but reduced contrast away from the geometric center. The half-ring provided a favorable balance between spatial resolution and contrast while maintaining half-wavelength element spacing. Within the half-ring geometry, FWHM increased beyond approximately z = 40 mm, identifying a preferred imaging region slightly below the geometric center. These results supported the half-ring geometry and informed placement of the breast within the array for subsequent imaging experiments.

### DWSA imaging improves image quality with optimized transmit sampling and receive aperture size

Having established the imaging benefit of the half-ring aperture, we next compared plane-wave (PW), single-element synthetic-aperture (SSA), and DWSA acquisitions to identify an efficient imaging sequence (Fig. 3a). The three sequences used 165, 128, and 125 transmit emissions, respectively. Cumulative transmit-intensity distributions normalized by the number of transmit events showed relatively center-oriented distribution with PW and substantially lower intensity within the ROI with SSA, whereas DWSA provided stronger and more uniform transmit coverage (Fig. 3b). Representative in vivo breast images showed clearer delineation of tissue structures and greater apparent contrast with SSA and DWSA than with PW (Fig. 3c). DWSA therefore combined the improved structure delineation with substantially greater transmit intensity than SSA with a comparable number of transmit events.

**Figure 3.**
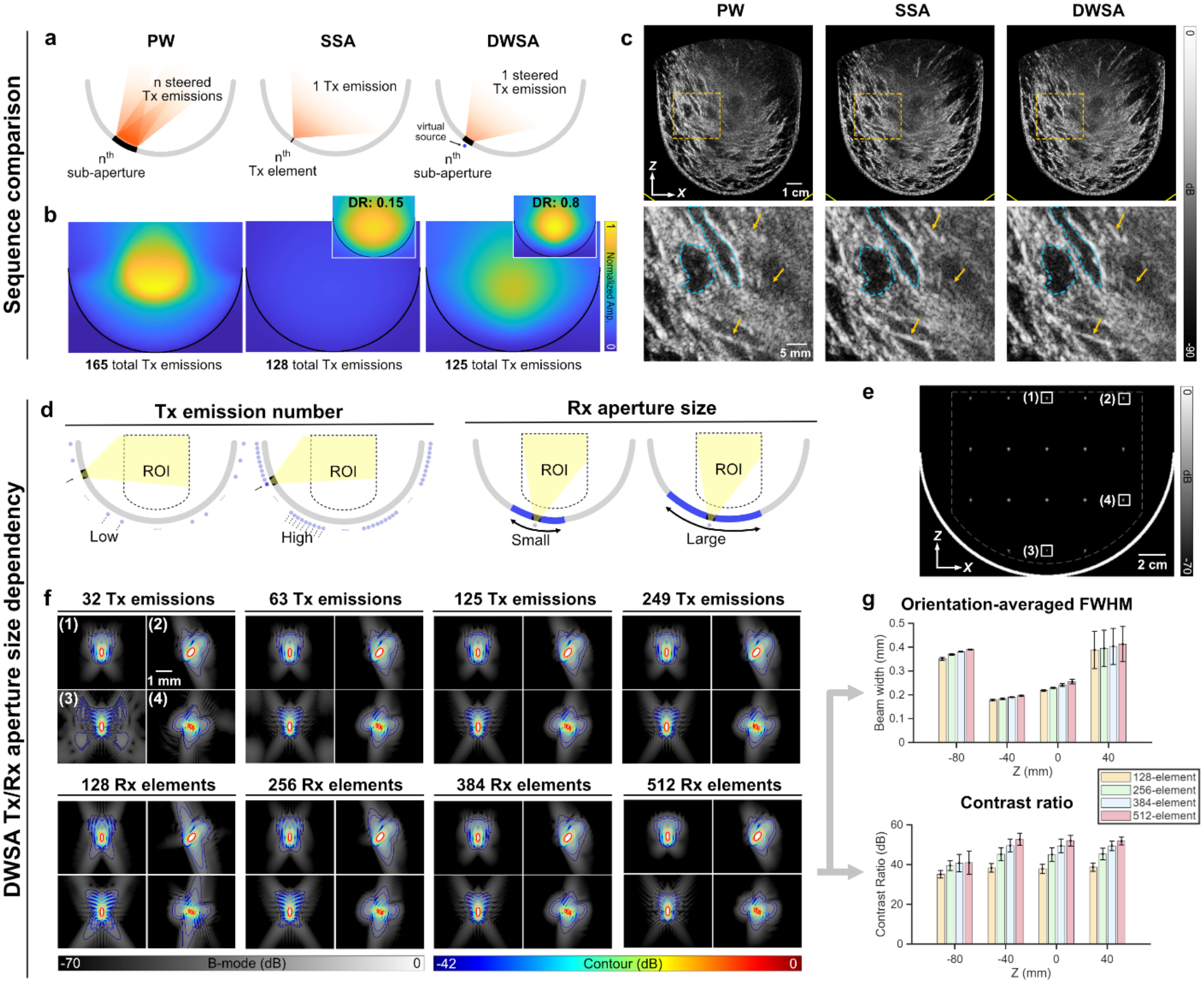
Improved image quality and sequence optimization with sparse DWSA. (a) Schematics of plane-wave (PW), single-element synthetic-aperture (SSA) and diverging-wave synthetic-aperture (DWSA) acquisitions. (b) Emission-averaged transmit intensity distributions for PW, SSA and DWSA, normalized to the common maximum across the three sequences. Insets for the SSA and DWSA show the same distributions with the display dynamic range (DR) reduced to 0–0.15 and 0–0.8, respectively. (c) Representative in vivo breast images reconstructed using PW, SSA and DWSA acquisitions. Top, full-field B-mode images; bottom, magnified views of the indicated regions. (d) Schematics illustrating variation in the number of transmit emissions and receive-aperture size for DWSA sequence optimization. (e) B-mode image of the simulation geometry comprising 18 point targets distributed throughout the imaging ROI. (f) Representative point-spread functions for 32, 63, 125 and 249 transmit emissions and receive apertures of 128, 256, 384 and 512 elements. During the transmit-emission sweep, the receive aperture was fixed at 384 elements, whereas 125 transmit emissions were used during the receive-aperture sweep; The PSFs for 125 Tx emission in the top row and 384 RX elements in the bottom row therefore corresponded to the same acquisition condition. (g) Orientation-averaged FWHM and contrast ratio across four z-axial target positions for the Rx aperture size sweep. Bars and error bars indicate the mean and standard deviation, respectively.

We then optimized the DWSA sequence by varying the number of transmit emissions from 32 to 249 and the receive aperture from 128 to 512 elements (Fig. 3d). Increasing the number of transmit emissions produced only marginal changes in PSF width across the ROI, while reducing off-axis responses primarily for targets close to the array (Fig. 3e, f). Little additional improvement was observed beyond 125 transmit emissions. Increasing the receive aperture produced a more pronounced improvement in contrast across the ROI, with progressively reduced off-axis responses while the main-lobe width remained comparatively stable. The mean contrast ratio increased from 37.76 dB with 128 receive elements to 47.99 dB with 384 elements, with a further increase to 50.31 dB at 512 elements, whereas the orientation-averaged FWHM changed modestly from 0.276 to 0.295 mm between 128 and 384 elements (Fig. 3g). At the near-field location closest to the array, the contrast ratio increased from 35.10 dB to 40.69 dB between 128 and 384 elements but improved by only a further 0.23 dB at 512 elements. These diminishing gains identified 125 transmit emissions and a 384-element receive aperture as a favorable operating point for subsequent phantom and in vivo imaging.

### Sound speed estimation and correction restore contrast and improve focusing consistency

To evaluate sound speed correction under the heterogeneous coupling geometry, we imaged an in-house agar-based tissue-mimicking phantom containing two anechoic inclusions and eight wire targets using three sound speed models: a naïve homogeneous model matched to the hydrophone-measured coupling gel sound speed (*c*_0_= 1,441 m/s), an optimized homogeneous model (*c*_0_= 1,470m/s) and a two-region model that separately represented the coupling gel and phantom (Fig. 4a). With the coupling-gel sound speed fixed, candidate phantom sound speeds were evaluated using SVDPE, which reached a minimum at 1,499 m/s, closely matching the independently measured reference value of 1,496 m/s (Fig. 4b). Relative to the naïve homogeneous model, homogeneous sound-speed optimization increased CNR from 0.60 and 0.65 to 1.72 and 1.69 for inclusions 1 and 2, respectively, and increased gCNR from 0.62 and 0.64 to 0.94 and 0.93. Incorporating the estimated phantom sound speed into the two-region model provided modest additional contrast improvement, yielding CNR values of 1.75 and 1.72 and gCNR values of 0.96 and 0.94 (Fig. 4c). Despite the substantial recovery of inclusion contrast with the optimized homogeneous model, focusing remained depth dependent, with the orientation-averaged FWHM varying from 0.168 to 0.397 mm across the wire targets (0.294 ± 0.080 mm). The two-region model reduced the mean FWHM by 19% to 0.238 ± 0.058 mm and narrowed its range to 0.143–0.300 mm, producing more consistently narrow PSFs across depth (Fig. 4d).

**Figure 4.**
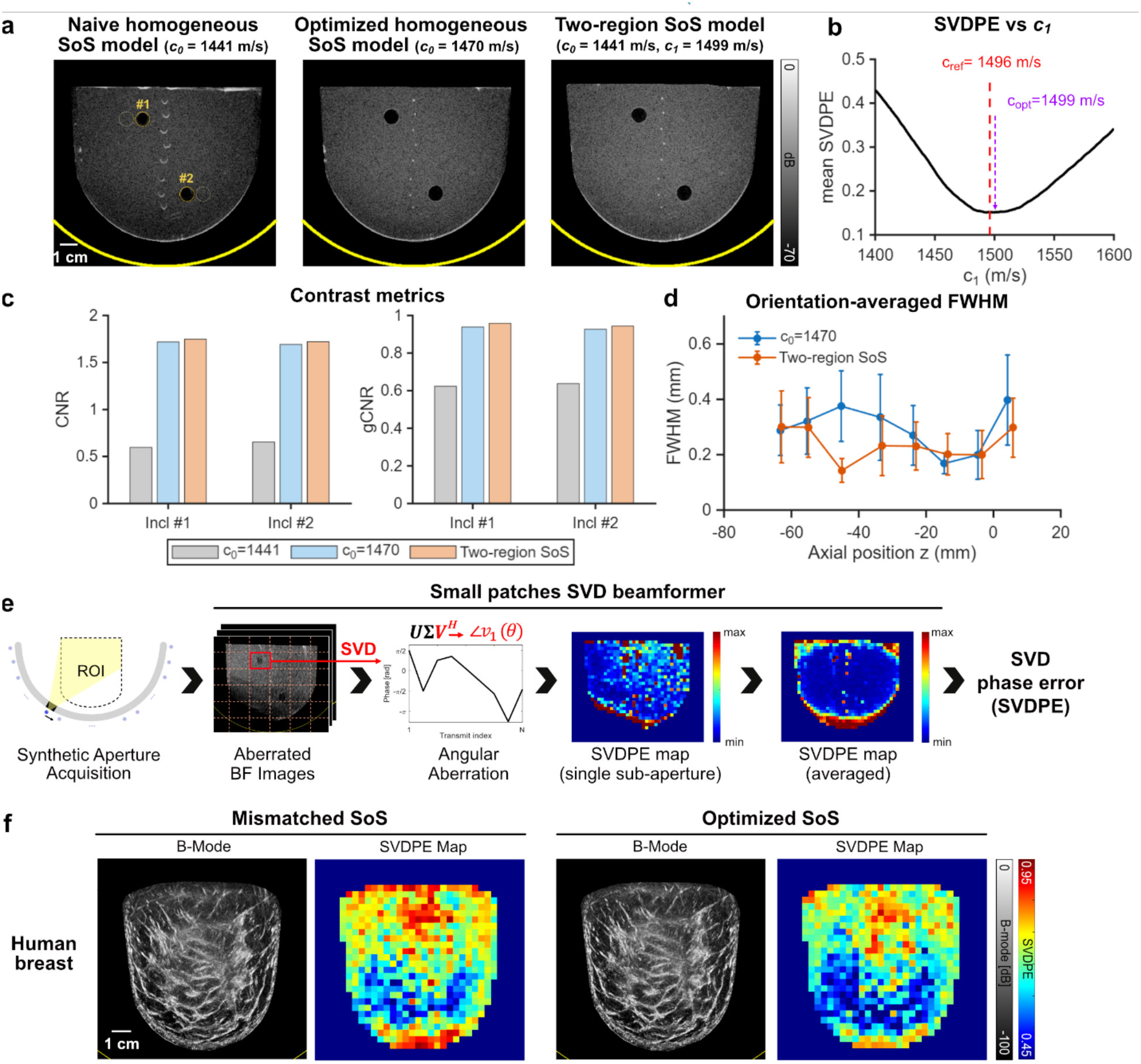
Improved image quality and focusing with sound speed optimization. (a) B-mode images of a tissue-mimicking phantom containing cylindrical inclusions and wire targets, reconstructed using a homogeneous sound speed model matched to the coupling gel (1,441 m/s), an optimized homogeneous model, and a two-region sound speed model representing the coupling gel and phantom separately. Yellow arcs and corner markers indicate the position of the half-ring array. (b) Mean SVD-derived phase error (SVDPE) as a function of the assumed phantom sound speed. The SVDPE minimum occurred at 1,499 m/s, in close agreement with the value of 1,496 m/s independently measured using hydrophone. (c) Contrast-to-noise ratio (CNR) and generalized contrast-to-noise ratio (gCNR) for the two cylindrical inclusions under the three sound speed models. (d) Orientation-averaged FWHM of the wire targets as a function of axial position z for the optimized homogeneous and two-region sound speed models. (e) Schematic of the SVDPE calculation from synthetic-aperture beamformed data. (f) Representative in vivo breast images reconstructed with mismatched and optimized tissue sound speeds, together with the corresponding SVDPE maps.

Within local image patches treated as isoplanatic, SVD was applied to transmit-dependent beamformed data, and phase dispersion among the components of the dominant right singular vector was quantified using SVDPE (Fig. 4e). Averaging across transmit sub-apertures yielded a spatial SVDPE map, with larger values indicating greater transmit-dependent phase dispersion. In vivo, sound-speed optimization reduced SVDPE and improved the delineation of internal breast structures relative to reconstruction with a mismatched tissue sound speed (Fig. 4f).

### Reverberation suppression and coherence weighting improve in vivo breast structure visibility and contrast

We performed in vivo breast imaging in healthy participants and present representative results from two participants with distinct breast echotextures to illustrate the effects of the complete image processing pipeline (Fig. 5). CF weighting was applied to individual delay-and-sum (DAS) reconstructions to suppress incoherent contributions, followed by coherent compounding of the resulting CF-DAS images and sigmoid gray-level mapping for final display (Fig. 5a). For the two participants shown, SVDPE estimated tissue sound speeds of 1,456 and 1,473 m/s, respectively (Fig. 5b), and each participant-specific estimate was used for both the reference and full-pipeline reconstructions. Reference images were reconstructed using DAS at the optimized tissue sound speed, whereas the full pipeline additionally incorporated RF-domain reverberation suppression, CF weighting, and sigmoid display mapping (Fig. 5c).

**Figure 5.**
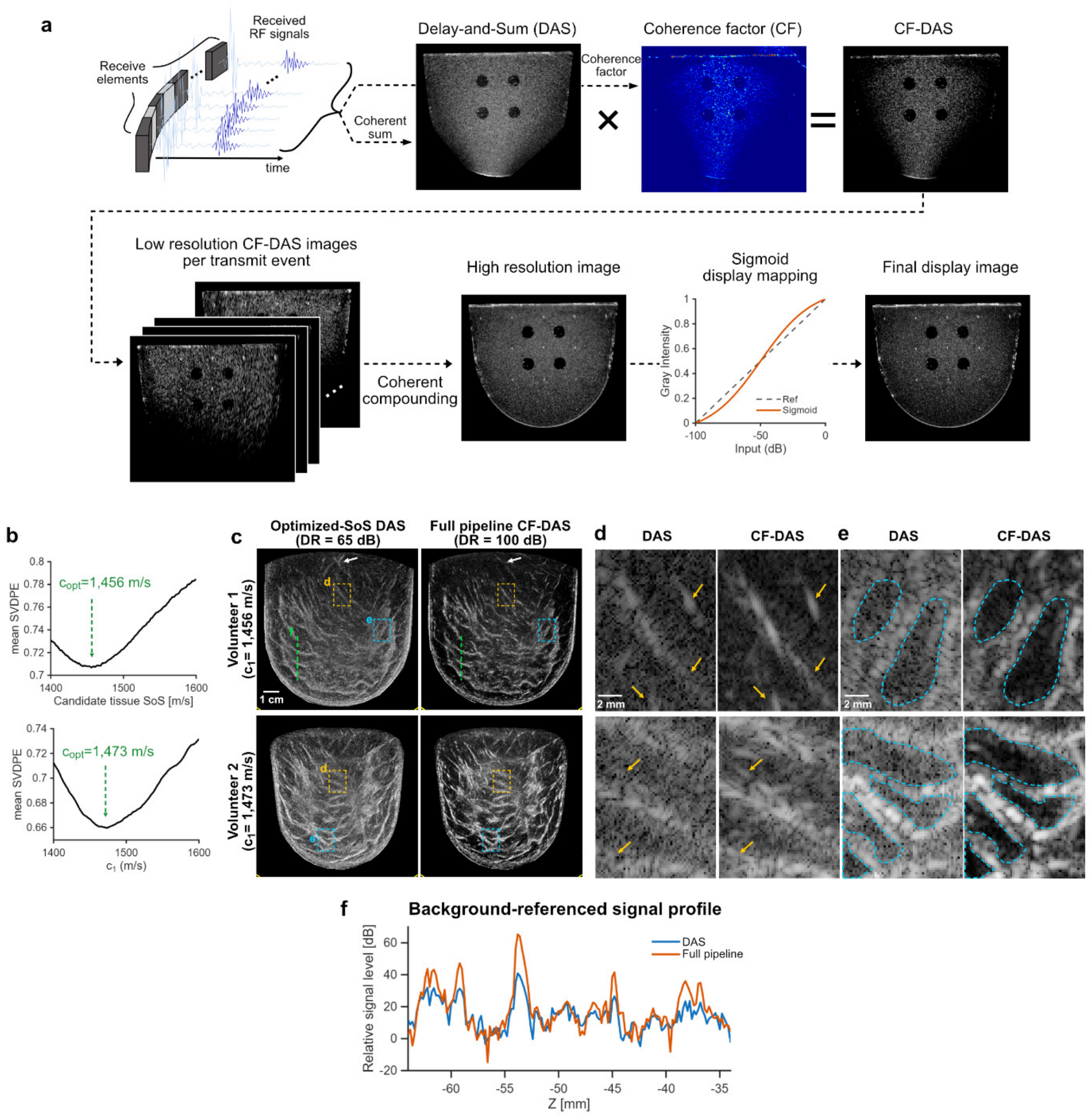
Reverberation suppression and coherence weighting for improved in vivo structure visibility and contrast. (a) Schematic of coherence-factor-weighted delay-and-sum (CF-DAS) image formation, coherent compounding, and sigmoid gray level mapping used for final image display. (b) SVDPE-based tissue sound speed optimization curves for the two volunteers, with the estimated tissue sound speeds indicated by the minimum of the curves. Volunteers 1 and 2 correspond to number 3 and 8 in Supplementary Table 1, respectively. (c) Representative B-mode images for two healthy volunteers reconstructed using reference DAS and the final processing pipeline. Both reconstructions used the same optimized tissue sound speed; the final images additionally incorporated RF gating for reverberation suppression, CF-DAS and sigmoid display mapping. (d) Magnified views of the yellow boxed regions in (c), with arrows highlighting improved delineation of echogenic tissue structure after final processing. (e) Magnified views of the blue boxed regions in (c), illustrating increased separation between hypoechoic regions and surrounding echogenic tissue. (f) Relative signal level profiles along the green dashed line in (c) for DAS and full pipeline CF-DAS.

Compared with reference DAS, the full processing pipeline suppressed diffuse background and reverberant signals while improving the visibility and continuity of echogenic tissue structures in both participants (Fig. 5c). In the magnified regions, thin echogenic structures were more clearly delineated after full processing, as indicated by the yellow arrows (Fig. 5d), while hypoechoic regions showed greater separation from surrounding echogenic tissue (Fig. 5e). A background-referenced signal profile extracted along the representative depth line showed greater peak-to-background separation with the full processing pipeline than with reference DAS (Fig. 5f).

### Volumetric breast imaging visualizes postsurgical anatomy with qualitative correspondence to MRI

Using a tissue-mimicking phantom containing spherical anechoic inclusions with diameters of 1, 2, and 3 cm, we evaluated volumetric reconstruction accuracy (Fig. 6a). Serial cross-sectional images resolved the inclusions in multiple orthogonal planes, enabling three-dimensional segmentation and volume reconstruction (Fig. 6a, b). The measured inclusion volumes were 0.349 ± 0.020 cm^3^ for the 1 cm inclusions (n=3), 3.435 ± 0.271 cm^3^ for the 2 cm inclusions (n=3), and 12.446 cm^3^ for the 3 cm inclusion (n=1), compared with nominal volumes of 0.524, 4.189, and 14.137 cm^3^, respectively. These measurements corresponded to volume underestimations of 33%, 18%, 12%, respectively (Fig. 6c).

**Figure 6.**
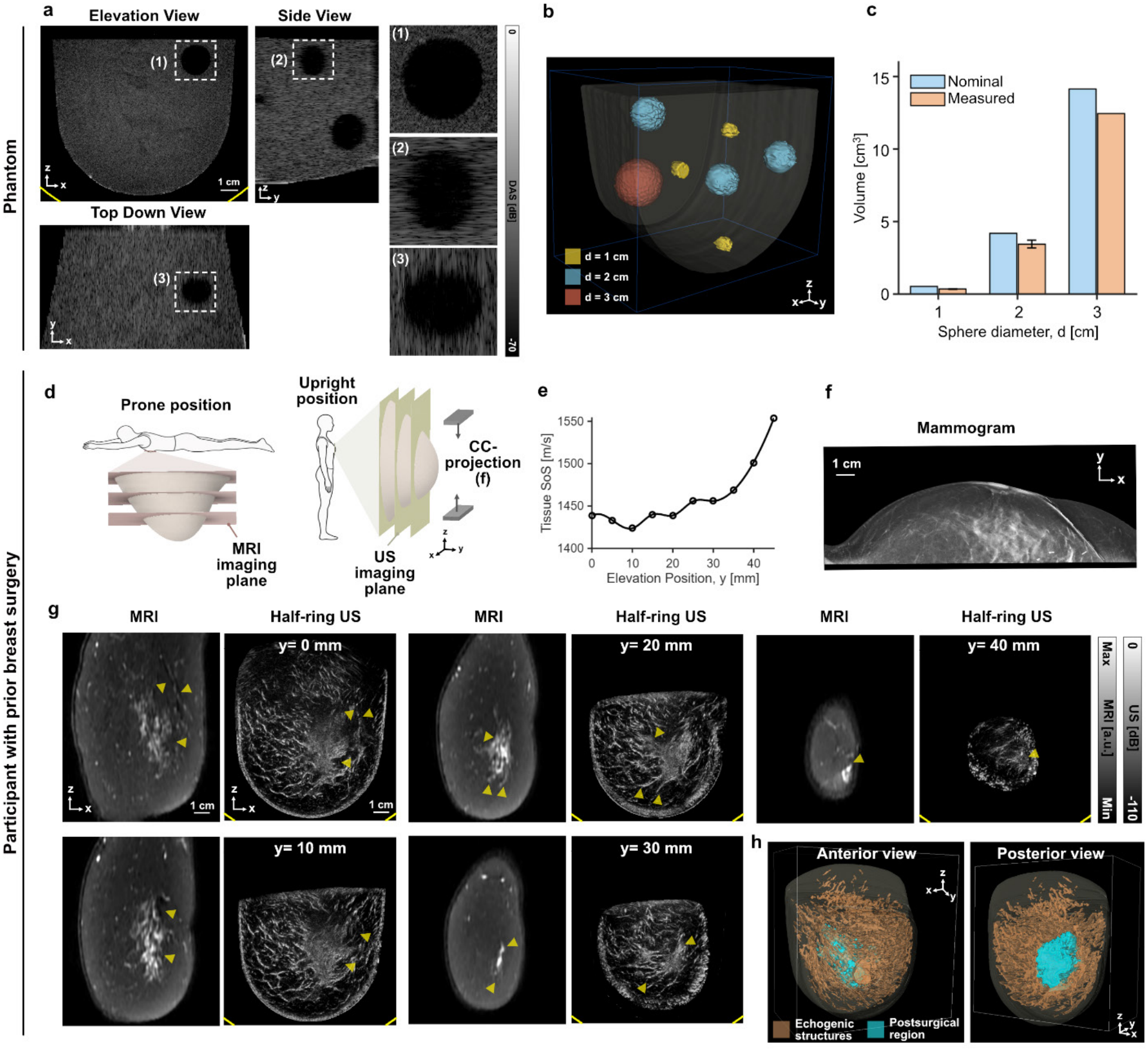
Volumetric phantom reconstruction and three-dimensional visualization of postsurgical breast anatomy with comparison to MRI. (a) Orthogonal B-mode views of a tissue-mimicking phantom containing spherical anechoic inclusions of 1, 2 and 3 cm diameter, with representative magnified views. (b) Three-dimensional rendering of the segmented phantom inclusions. (c) Measured versus nominal inclusion volumes. Bars and error bars indicate mean and standard deviation, respectively (n = 3 each for 1- and 2-cm inclusions; n = 1 for the 3-cm inclusion). (d) Imaging geometry for a participant with prior breast mass excision: prone MRI, upright ultrasound and craniocaudal (CC) mammography. (e) Tissue sound-speed profile along the elevational direction. Symbols indicate SVDPE estimates at 10 positions, and the line shows interpolation. (f) CC mammogram of the same breast. (g) T2-weighted MRI sections alongside ultrasound cross-sections displayed at 10-mm elevational intervals. Yellow arrowheads highlight similar structures in both modalities, indicating qualitative anatomical correspondence. (h) Three-dimensional rendering of internal echogenic structures (brown) and the segmented postsurgical region (cyan). Anterior and posterior views look from the nipple toward the chest wall and in the reverse direction, respectively.

We next applied automated elevational scanning to volunteers and to a participant with a history of breast mass excision and subsequent scarring at the surgical site. Spatially indexed ultrasound cross-sections were assembled into a three-dimensional breast volume. Each volume contains more than 150 elevational cross sections, and we estimated the tissue SoS using SVDPE at 10 selected elevational position, then interpolated these estimates in beamforming. Ultrasound imaging was performed in an upright position. For the postoperative participant, MRI was also acquired in the prone position (Fig. 6d). Tissue sound speed values ranged from 1,424 to 1,554 m/s (Fig. 6e). A craniocaudal mammogram of the same breast provided an additional anatomical reference (Fig. 6f).

The postsurgical region exhibited relatively high signal intensity on T2-weighted MRI and an echotexture distinct from that of the surrounding breast tissue on ultrasound. Representative ultrasound cross-sections displayed at 10-mm elevational intervals showed qualitative anatomical correspondence with the accompanying MRI sections despite differences in breast configuration between the two imaging positions (Fig. 6g). Three-dimensional rendering further visualized the segmented postsurgical region and its spatial relationship to surrounding echogenic structures from anterior and posterior perspectives (Fig. 6h). Comparable visualization of internal echogenic architecture and a similar overall pattern of tissue sound-speed variation along the elevational direction were also observed in a healthy volunteer (Supplementary Fig. 5).

## DISCUSSION

In this study, we developed an automated large-aperture pulse-echo ultrasound system that enables wide-field volumetric breast imaging in an upright, minimally-compressed configuration. The overall design allowed for volumetric acquisition of 16-bit floating point samples, with a ∼30 frame/second rate, sub millimeter in-plane spatial resolution, direct storage of 80 GB of RF data, and rapid image processing. The platform’s four-GPU parallel processing architecture (Supplementary Fig. 1d) enabled real-time cross-sectional imaging, providing immediate image feedback for breast positioning. After acquisition, a novel processing pipeline rejected reverberation artifacts, estimated regional SoS and corrected for differences in optimized beamformation, and finally applied an optimized coherence factor-weighted algorithm to improve image contrast. Thus, the overall pipeline was personalized to the individual’s tissue components and adapted to regional variations. This advanced processing provides an example of the enhancements in medical image acquisition and processing that can be developed with high fidelity data and powerful GPUs.

Two design considerations were central to the physical design of the transducer and patient interface. First, given the 1024-channel limit of our acquisition system for simultaneous data acquisition without multiplexing, the half-ring geometry was selected to achieve a favorable balance between spatial resolution and contrast across a breast-sized field of view. Relative to the quarter-ring, the broader aperture substantially improved spatial resolution and its uniformity without compromising contrast. Extending the same 1024-element architecture to a full-ring further improved spatial resolution, but reduced contrast across much of the imaging region. Under the fixed hardware and comparable transmit emission number constraints used here, the increased angular coverage of the full-ring was accompanied by both a larger element pitch and coarser angular sampling between successive transmit locations, contributing to the observed reduction in contrast. Second, a U-shaped coupling gel was used to maintain broad acoustic access around the breast without requiring full water-bath immersion. This coupling geometry enabled imaging in an upright position, potentially reducing positioning demands for individuals who have difficulty assuming or maintaining conventional prone or supine positions. Such positioning requirements represent a practical limitation; for example, clinical studies of immersion-based USCT have excluded participants who were unable to assume or maintain the required prone position^21^.

The acquisition protocol was optimized for efficiency and image quality. Sparse DWSA acquisition requires only 125 transmit emissions per cross-section, with parallel acquisition without multiplexing. At a pulse repetition frequency of 4 kHz, this sequence yields a nominal acquisition time of approximately 31 ms per cross-section. Combined with motorized elevational scanning, this approach enabled acquisition of one breast volume in approximately 10 s. For comparison, published protocols for transmission-based USCT systems report whole-breast acquisition times of approximately 2 min for SoftVue^31^ and 8–12 min for the QT Scanner 2000^32^ The short acquisition window may make volumetric breast imaging more practical in clinical settings by shortening the time patients need to maintain a stable imaging position and facilitating repeat acquisitions when needed.

In addition, sparse DWSA imaging provided better image quality than PW acquisition in vivo while maintaining substantially higher transmission intensity than SSA (and therefore enhanced the reflected intensity) (Fig. 3)^29^. The reduced performance of PW acquisition was also evident in the phantom experiment, where spatial resolution varied with depth and broader PSFs were observed at selected far-field targets (Supplementary Fig. 3). One possible contributing factor is the sensitivity of PW acquisition to local mismatch between the sound speed assumed in the transmit-delay calculation and the actual sound speed of the coupling gel, the first medium encountered along the propagation path. For a linear array, even a uniform error in the assumed sound speed can largely appear as a change in effective steering angle while preserving a planar wavefront. Over the curved aperture, however, the same delay error cannot generally be represented by a single plane-wave direction and may instead introduce residual wavefront curvature and phase aberration^33,34^. For DWSA acquisition, the same propagation error has less impact as it manifests primarily as a local displacement of the effective virtual source. Although the reconstruction assumes the nominal virtual-source position and therefore does not explicitly correct this perturbation, the resulting error is confined to each local transmit aperture, and the associated angular and wave-front curvature errors diminish as the propagation distance becomes large relative to the virtual source displacement.

The incorporation of a personalized SoS estimate is an important component of our pipeline. In the present system, one important source of propagation model error is constrained by the coupling geometry: the coupling gel forms the first acoustic layer encountered by the transmitted wavefront, and its sound speed is independently measured before imaging. This known near field propagation condition likely contributes to the robustness of the reduced-order sound speed model used here.

Within an individual, SoS varied with distance from the chest wall. In both the participant with prior surgery and the healthy volunteer, the estimated effective sound speed generally increased toward the nipple (Fig. 6e and Supplementary Fig. 5b). This trend is consistent with the known difference in sound speed between adipose and fibroglandular breast tissues, with adipose tissue exhibiting lower sound speed than fibroglandular or parenchymal tissue^35^, and with prior anatomical studies showing a greater concentration of fibroglandular tissue toward the anterior breast^36^. These observations suggest that, with spatially resolved sound speed estimation and further validation, pulse-echo sound speed estimation could provide a complementary quantitative measure of breast tissue composition and potentially support spatial mapping of adipose- and fibroglandular-dominant regions^35,37^. Recent pulse-echo autofocusing approaches may provide additional correction by estimating the distribution of sound speed within tissue directly from residual phase error information^38^. Such methods could complement the present reconstruction framework when further reduction of residual aberration is required.

Coherence-factor weighting then suppressed sidelobe and incoherent contributions^29,39^, and a portion of the multiply scattered signals that exhibit reduced spatial coherence after beamforming. This property may be particularly relevant in breast imaging, where multiple scattering can contribute appreciably to the received backscattered signal because of the heterogeneous tissue structure^40^. Consistent with previous large-aperture imaging studies, CF-DAS therefore provides an additional mechanism for improving image contrast beyond conventional DAS beamforming^29^. This same coherence selectivity, however, can preserve and make relatively more conspicuous strongly coherent reflections and reverberations arising from the coupling gel assembly. We therefore treated these predictable artifacts separately rather than relying on CF weighting alone. Measurements acquired with the water-filled U-shaped coupling gel assembly were used as a control to distinguish recurrent gel-interface signatures from signals introduced by the breast, and RF signals were masked only where these artifact trajectories could be separated from the expected tissue-return region (Supplementary Fig. 4). Finally, sigmoid gray-level mapping was used only to redistribute the displayed dynamic range. Such mapping distributes echogenic structures across the image dynamic range and may therefore facilitate interpretation.

Three-dimensional target geometry was recovered across a range of inclusion sizes, while also revealing the expected anisotropy between in-plane and elevational resolution. The present array provides a large synthetic aperture within each cross-sectional plane, whereas elevational focusing is determined primarily by the fixed acoustic lens. Therefore, inclusion boundaries were less sharply defined in the elevational direction, consistent with the broader elevational PSF (Fig. 6a). Expressed as equivalent spheres, the measured mean volumes corresponded to radii 0.62–0.64 mm smaller than the nominal radii across the three inclusion sizes. This approximately constant difference is consistent with an inward boundary offset under a spherical approximation, which would produce larger relative volume errors in smaller inclusions. Elevational partial-volume effects and manual boundary delineation may contribute to this pattern, although their contributions cannot be distinguished from possible deviations in the actual inclusion dimensions using the present measurements. Elevational deconvolution or coherent synthetic-aperture focusing across adjacent scan positions could therefore be incorporated in future implementations to improve out-of-plane resolution^41,42^.

Volumetric imaging allows a region of postsurgical change to be interpreted in the context of surrounding breast architecture. Spatially indexed cross-sections provide a means to examine its continuity across the imaged volume and its relationship to adjacent echogenic structures, adding depth information to the projected anatomy represented by conventional two-dimensional mammography (Fig. 6f). The MRI comparison provides additional support for this anatomical interpretation. However, upright ultrasound and prone MRI depict the breast under different mechanical loading conditions, so differences in apparent geometry cannot be attributed solely to reconstruction error. Future comparisons should account for this deformation when evaluating anatomical correspondence and regional delineation.

The rendered internal echogenic structures should not be interpreted as a direct map of fibroglandular tissue. These structures may include not only fibroglandular tissue but also Cooper’s ligaments and connective tissue septa separating adipose lobules^43,44^. Distinguishing these sources of echogenicity, potentially by combining morphological information with spatially resolved sound-speed estimates, could enable more specific three-dimensional mapping of fibroglandular tissue in future implementations.

This work establishes a large-aperture pulse-echo approach to tomographic breast imaging that combines sparse diverging wave acquisition, acoustic coupling, sound speed-corrected reconstruction, and automated volumetric scanning. The platform occupies a distinct design space between conventional hand-held breast ultrasound and transmission ultrasound tomography: rather than relying on localized manual scanning or full quantitative inversion of acoustic properties, it provides wide-field cross-sectional imaging that can be assembled into three-dimensional breast volumes in an upright, minimally-compressed configuration without full water-bath immersion. Because the system retains a pulse-echo acquisition architecture, the same large-aperture platform could also support complementary Doppler-based flow imaging, super-resolution vascular imaging, and shear-wave elastography. Continued development of elevational focusing and spatially resolved sound speed estimation may further improve volumetric accuracy and tissue specificity, while validation in larger and more diverse patient cohorts will be required to establish reproducibility and clinical performance.

## METHODS

### Half-ring array and imaging system

The 1024-element half-ring array was designed and fabricated in collaboration with Imasonic (Voray-sur-l’Ognon, France) with a center frequency of 2.5 MHz. The elements were distributed in a single plane over a 176° angular aperture along a 20-cm-diameter arc, with an element pitch of 0.3 mm (approximately one-half wavelength). Each element had an elevational dimension of 14 mm, and no acoustic lens was integrated into the transducer. Instead, an in-house silicone acoustic lens (Let’s Resin 15A Clear Silicone, China) with a radius of 35-mm and a measured sound speed of approximately 1,000 m/s was fabricated and positioned between the coupling gel and the array to improve elevational focusing (Supplementary Fig. 2). The array was connected to four synchronized 256-channel Vantage NXT systems (Verasonics Inc., Kirkland, WA, USA), providing simultaneous access to all 1024 elements without multiplexing.

The breast coupling gel was formed using an oil-based tissue-mimicking gel (SimuGel #0, Humimic Medical, Greenville, SC, USA). U-shaped coupling gel was fabricated using in-house molds produced with a 3D printer (X1-Carbon, Bambu Lab, Shenzhen, China) and heat-resistant PA6-CF filaments (Bambu Lab, Shenzhen, China). Multiple coupling gel inserts with opening sizes ranging from 90 to 130 mm were prepared to accommodate different breast sizes (Supplementary Fig. 1b). A compliant upper coupling layer was fabricated using a softer gel (SimuGel #5, Humimic Medical, Greenville, SC, USA) and placed over the breast under mild mechanical loading to conform to the breast surface and reduce residual gaps. Coupling water was degassed for at least 30 min and warmed to 37°C before human imaging. A small amount (<100 mL) was subsequently introduced to fill residual spaces between the breast and the surrounding coupling gel.

The coupling gel was mechanically supported by two aluminum arc-shaped frames matched to the half-ring geometry and separated by 10 cm along the elevational direction. A thin plastic film was then attached across the supports to provide a surface for placement of the coupling gel (Supplementary Fig. 1a). The array assembly was mounted on a motorized linear translation stage oriented along the elevational direction. To reduce friction between the stationary coupling gel and the translating silicone lens and supporting film, an in-house lubricant-delivery system was incorporated beneath the supporting film near the lens. Lubricant was supplied through four openings distributed along the arc during elevational translation.

### Pulse-echo acquisition sequence

Each cross-sectional image was acquired using DWSA sequence. A total of 125 transmit events were distributed across the half-ring aperture. For each event, a contiguous 32-element transmit sub-aperture with Hanning apodization, corresponding to an angular aperture of approximately 5.5°, generated a diverging wave from a virtual source located behind the active aperture using a transmit F-number of 0.5. The transmit angle was slightly steered toward target points along the central imaging axis, with the target depth varying symmetrically from 0 to −50 mm across the half-ring aperture. The transmit sub-aperture was electronically translated along the half-ring between successive emissions. Backscattered RF signals were recorded using a contiguous 384-element receive aperture centered on the transmit location with Hanning apodization, corresponding to an approximately 66° receive angular aperture.

For comparison with DWSA, PW and SSA sequences were also implemented. The PW sequence used 15 transmit-aperture positions distributed across the half-ring with 50% overlap between adjacent positions. At each position, a nominal 128-element transmit sub-aperture generated 11 plane waves steered from −20° to +20° in 4° increments, resulting in 165 transmit events. Backscattered signals were recorded using a 384-element receive aperture centered on each transmit position, with Hanning apodization applied to both the transmit and receive apertures. The SSA sequence used 128 single-element transmit events distributed uniformly across the half-ring aperture, with a 384-element receive aperture centered on each active transmit element. Hanning apodization was applied to the receive aperture.

### In silico simulations

In silico simulations were performed using the Verasonics Research Ultrasound Simulator (Verasonics Inc., Kirkland, WA, USA) to evaluate array geometry and acquisition-sequence parameters. Simulations were performed at a center frequency of 2.5 MHz in a homogeneous medium with a sound speed of 1,450 m/s. The simulated B-mode images were initially reconstructed on a 0.25 mm Cartesian grid. For PSF analysis, a local region extending ±10 wavelengths around each point target was subsequently re-beamformed on a finer 0.02 mm grid to minimize discretization effects in the resolution measurements.

To evaluate array geometry under a fixed 1024-element architecture, quarter-ring, half-ring, and full-ring configurations spanning 88°, 176°, and 360°, respectively, were simulated with the same approximately 20-cm diameter. Because the same number of elements was distributed over different angular extents, the corresponding element pitches were approximately 0.15, 0.30, and 0.60 mm, respectively. The active transmit and receive apertures were adjusted to maintain comparable physical angular apertures of approximately 5.5° and 66°, using 64/768, 32/384, and 16/192 transmit/receive elements for the quarter-, half-, and full-ring configurations, respectively. Diverging waves were generated using a transmit F-number of 0.5 with Hanning apodization, and the transmit direction was oriented toward the geometric center of each array. Twenty-one point targets were distributed throughout the imaging region of interest at identical locations for the three array configurations. A total of 121, 125, and 128 transmit events were distributed across the quarter-, half-, and full-ring apertures, respectively.

To compare the transmit intensity maps of the three acquisition schemes, transmit-field simulations were performed for the PW, SSA, and DWSA sequences using the same half-ring geometry. The PW, SSA, and DWSA sequences comprised 165, 128, and 125 transmit events, respectively. For each sequence, the transmit-intensity distributions from individual emissions were calculated using the Verasonics transmit-field simulation and summed across all transmit events. The accumulated intensity was divided by the number of transmit events to obtain an event-averaged transmit intensity map. The resulting maps for the three acquisition schemes were then jointly normalized to the maximum value across all three sequences to preserve their relative transmit-intensity differences.

DWSA acquisition parameters were further evaluated using simulations of 18 point targets distributed throughout the imaging region. The number of transmit events was varied among 32, 63, 125, and 249 while maintaining a 32-element transmit sub-aperture and a 384-element receive aperture. The transmit locations spanned approximately the same synthetic aperture, with progressively finer spatial sampling as the number of transmit events increased. The receive aperture was separately varied among 128, 256, 384, and 512 elements while maintaining 125 transmit events and the same 32-element transmit sub-aperture. To isolate the effects of transmit sampling and receive-aperture size, each virtual source was positioned relative to the local transmit aperture using a transmit F-number of 0.5 and steering toward a fixed target at (x, z) = (0, −20 mm). Hanning apodization was applied to both the transmit and receive apertures.

### Phantom preparation

Agar-based tissue-mimicking phantoms were prepared using 3% (w/v) agar, with 1.5% (w/v) silicon carbide (SiC) added to the background material to provide acoustic scattering. Hypoechoic inclusions were formed using the same agar formulation without SiC. For cylindrical inclusions, resin-printed cylindrical inserts were positioned within the mold before casting the scattering agar background; after the agar had solidified, the inserts were removed and the resulting cavities were filled with the nonscattering agar mixture. For spherical inclusions, 1-, 2-, and 3-cm-diameter spheres were first fabricated using 3D printed molds and the nonscattering agar mixture, then embedded into the scattering background after it had cooled to approximately 40 °C. For point-target measurements, 50-*μ*m-diameter tungsten wires were secured across the mold before casting the agar background.

### Human imaging protocol

Human breast imaging was performed under a protocol approved by the Stanford University Institutional Review Board (IRB-58148). Written informed consent was obtained from all participants before imaging. We imaged nine participants, comprising eight healthy volunteers and one participant with a history of breast mass excision (Supplementary Table 1). Participants were positioned upright, with the breast placed within the opening of the U-shaped coupling gel and a compliant upper coupling layer applied under mild mechanical loading to maintain acoustic contact. For volumetric imaging, the array was translated along the elevational direction at 0.3-mm spatial intervals; the representative 45 mm scan shown in Fig. 6 comprised 150 cross-sectional acquisitions and was completed in approximately 10 s. Acoustic output was characterized using a calibrated hydrophone (HNP-0400, Onda Corporation, Sunnyvale, CA, USA), with measured mechanical index (MI) of 0.18.

### Image reconstruction and processing

Real-time images were displayed to guide breast positioning using the architecture shown in Supplementary Fig. 1d. All reconstructions and postprocessing used for the analyses reported here were performed offline in MATLAB (MathWorks, Natick, MA, USA) using custom CUDA-accelerated beamforming code on a workstation equipped with an NVIDIA TITAN RTX (24 GB; NVIDIA, Santa Clara, CA, USA). Simulation and phantom datasets were reconstructed using DAS beamforming without RF-domain gating, coherence-factor weighting, or sigmoid display mapping. For in vivo datasets, RF-domain gating was applied before beamforming, followed by CF-DAS and sigmoid gray-level mapping for final image display.

Recurrent coupling-interface signals were selectively suppressed in the RF domain. A water-only acquisition of the coupling assembly was used as a reference to identify interface-associated signal trajectories. At ten selected key frames distributed throughout each volumetric scan, upper and lower boundaries defining the RF region to be retained were manually delineated for each transmit event. Signals outside the retained band were suppressed, with a cosine taper applied at the mask boundaries to avoid abrupt transitions. When a localized reflection artifact remained within the retained band, an additional polygonal mask was used to attenuate the corresponding RF region with tapered boundaries. The manually defined masks were propagated to the remaining elevational frames using correlation-based interface tracking. For each frame, interface displacement relative to the assigned key frame was estimated independently for each transmit event by normalized cross-correlation of one-dimensional RF-magnitude profiles near the coupling interface. The median displacement across transmit events was used as a frame-wise offset and smoothed across neighboring frames assigned to the same key frame. The upper and lower mask boundaries, together with any localized suppression regions, were shifted by the estimated displacement and applied to the RF data before beamforming.

After RF gating, an initial B-mode image was reconstructed using CF-DAS with a uniform sound speed of coupling gel and conventional homogeneous-medium time-of-flight (ToF) calculations. The coupling-gel, residual-water, and breast-tissue boundaries were manually segmented from the reconstructed image. The sound speed of the coupling gel was measured before imaging, and the water sound speed was determined from the water temperature.

Breast-tissue sound speed was estimated by minimizing a SVDPE metric. For each candidate tissue sound speed, transmit-dependent complex images were reconstructed using DAS on a 0.2-mm Cartesian grid. The reconstructed images were analyzed using 4-mm square spatial patches with a 3.6-mm patch pitch. Within each spatial patch, the transmit sequence was divided into overlapping groups of 20 consecutive events, with five events shared between adjacent groups (25% overlap), and the corresponding complex pixel values were arranged into a matrix *M*, with spatial samples along the rows and transmit events along the columns. The dominant right singular vector *v*_1_ was obtained from the singular-value decomposition *M* = *U*Σ*V*^*H*^. Phase dispersion among its components was quantified using circular statistics based on the squared mean resultant length^45,46^:

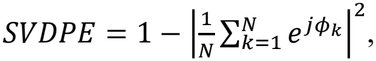

where N=20 is the number of transmit events within each sub-aperture, *ϕ*_*k*_ = arg(*v*_1,*k*_) is the phase of the k^th^ component of *v*_1_. SVDPE values were averaged across overlapping transmit sub-apertures to generate a spatial SVDPE map. Candidate tissue sound speeds from 1,400 to 1,600 m/s were evaluated at 1 m/s intervals, and the mean SVDPE over the valid tissue region was calculated for each candidate. A three-point moving average was applied to the resulting SVDPE curve, and the sound speed corresponding to its minimum was selected. For the homogeneous phantom comparison, a single uniform sound speed was similarly optimized by selecting the candidate value that minimized the mean SVDPE. For volumetric datasets, tissue sound speed was estimated at selected elevational positions and spline-interpolated along the elevational direction to assign a tissue sound speed to each cross-sectional frame.

The segmented medium boundaries and corresponding sound speeds were combined to construct a spatially varying sound speed map. For datasets in which sound-speed correction altered the apparent medium boundaries, the segmentation was updated once before the final reconstruction. Transmit and receive time-of-flight values were calculated by integrating slowness along straight propagation paths from the virtual source and receive element, respectively, to each image location:

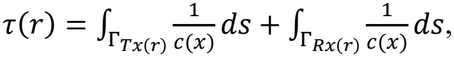

where *c*(*x*) denotes the local sound speed at position *x*, and *x* = *x*(*s*) parameterizes the straight propagation path by path length *s*. Γ_*Tx*(*r*)_ and Γ_*Rx*(*r*)_ denote the straight paths from the virtual source and receive element, respectively, to the image location *r*. Each propagation path was adaptively sampled according to the spatial resolution of the sound speed map, with the local sound speed obtained by bilinear interpolation. The known thickness and sound speed of the silicone acoustic lens were separately incorporated into the ToF calculation. The resulting delays were used for CF-DAS^29^, followed by coherent compounding across transmit events. Final B-mode images were displayed using a 512-level sigmoid grayscale colormap with a normalized focus of 0.5 and a sharpness parameter of 5. The display dynamic range was adjusted according to the reconstruction and dataset, as indicated in the corresponding figures.

### Volumetric reconstruction and visualization

Consecutive cross-sectional reconstructions were assembled in acquisition order using the known elevational spacing to form three-dimensional image volumes. Image amplitudes were normalized to a common maximum across the volume before conversion to decibel scale to preserve relative intensity across elevational positions. For three-dimensional visualization, the reconstructed volumes were imported into 3D Slicer (version 5.8.1)^47^. Structures within the breast boundary were segmented using a −70 dB intensity threshold, after which small isolated connected components were removed and the segmentation was smoothed before surface rendering.

### Image quality and quantitative evaluation

Spatial resolution was quantified from the PSF of each simulated point target and wire target in phantom. For each target, directional amplitude profiles passing through the local PSF maximum were sampled over 180 orientations from 0° to 179° in 1° increments. The full width at half maximum (FWHM) for each orientation was defined as the distance between the two interpolated −6 dB crossings surrounding the PSF maximum, *FWHM*(*θ*) = *r*_+_(*θ*) − *r*_−_(*θ*), where *r*_−_ and *r*_+_ denote the –6 dB crossing locations on either side of the peak along orientation *θ*. The orientation-averaged spatial resolution was calculated by averaging the directional FWHM values over all 180 orientations. Lateral and axial FWHM values were obtained from the 0° and 90° profiles, respectively.

Point-target contrast ratio (CR) was calculated from a circular signal region with a radius of 2.5-wavelength centered on the PSF maximum and the remaining local analysis region as background:

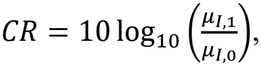

where *μ*_*I*,1_ and *μ*_*I*,0_ denote the mean signal intensities, *I* = |*A*|^2^, within the signal and background regions, respectively. For the hypoechoic cylindrical inclusions, contrast-to-noise ratio (CNR) and generalized contrast-to-noise ratio (gCNR) were calculated following established definitions^48^:

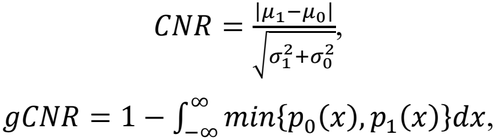

where *μ*_1_ and *σ*_1_ denote the mean and standard deviation within the inclusion ROI, *μ*_0_ and *σ*_0_ denote those of the surrounding background ROI, and *p*_1_ (*x*), *p*_0_(*x*) are the corresponding signal-intensity probability density functions.

For comparison of background suppression in Fig. 5f, a line profile was extracted along the indicated path in the reconstructed image. The background reference, *A*_*ref*_, was defined as the mean amplitude of the lowest 10% of samples along the profile, and the background-referenced amplitude was calculated as *L*(*z*) = 20 log_10_(*A*(*z*)/*A*_*ref*_), where *A*(*z*) denotes the beamformed signal amplitude along the profile.

For volumetric accuracy assessment, the spherical inclusions were manually segmented from the reconstructed three-dimensional image volumes. The measured inclusion volumes were obtained from the segmented voxel volumes and compared with the corresponding nominal sphere volumes. Relative volume error was calculated as the absolute difference between the measured and nominal volumes normalized by the nominal volume.

## ACKNOWLEDGEMENTS

We thank Jeff Gamelsky at EnMasse Design for his assistance with machining components for the breast imaging system. This work was supported by the National Institutes of Health grant R01CA258807.

## DATA AVAILABILITY

Data will be made available on request.

## REFERENCES

1. CDC. Breast Cancer Statistics. Breast Cancer https://www.cdc.gov/breast-cancer/statistics/index.html (2025).

2. Cancer of the Breast (Female) -Cancer Stat Facts. SEER https://seer.cancer.gov/statfacts/html/breast.html.

3. Miglioretti, D. L. et al. Radiation-Induced Breast Cancer Incidence and Mortality From Digital Mammography Screening: A Modeling Study. Ann Intern Med 164, 205–214 (2016).

4. Boyd, N. F. et al. Mammographic Density and the Risk and Detection of Breast Cancer. N Engl J Med 356, 227–236 (2007).

5. Brem, R. F., Lenihan, M. J., Lieberman, J. & Torrente, J. Screening Breast Ultrasound: Past, Present, and Future. American Journal of Roentgenology 204, 234–240 (2015).

6. Rafferty, E. A. et al. Breast Cancer Screening Using Tomosynthesis and Digital Mammography in Dense and Nondense Breasts. JAMA 315, 1784–1786 (2016).

7. Van Der Waal, D. et al. Pain Experience and Image Quality with Curved versus Standard Compression for Breast Cancer Screening Mammography: A Randomized Controlled Trial. Radiology 312, e232680 (2024).

8. Comstock, C. E. et al. Comparison of Abbreviated Breast MRI vs Digital Breast Tomosynthesis for Breast Cancer Detection Among Women With Dense Breasts Undergoing Screening. JAMA 323, 746–756 (2020).

9. Kuhl, C. K. et al. Supplemental Breast MR Imaging Screening of Women with Average Risk of Breast Cancer. Radiology 283, 361–370 (2017).

10. Monticciolo, D. L., Newell, M. S., Moy, L., Lee, C. S. & Destounis, S. V. Breast Cancer Screening for Women at Higher-Than-Average Risk: Updated Recommendations From the ACR. Journal of the American College of Radiology 20, 902–914 (2023).

11. Berg, W. A. et al. Combined screening with ultrasound and mammography vs mammography alone in women at elevated risk of breast cancer. Jama 299, 2151–2163 (2008).

12. Ohuchi, N. et al. Sensitivity and specificity of mammography and adjunctive ultrasonography to screen for breast cancer in the Japan Strategic Anti-cancer Randomized Trial (J-START): a randomised controlled trial. The Lancet 387, 341–348 (2016).

13. Iranmakani, S. et al. A review of various modalities in breast imaging: technical aspects and clinical outcomes. Egypt J Radiol Nucl Med 51, 57 (2020).

14. Garrett, D. C. et al. Whole cross-sectional human ultrasound tomography. Nat. Biomed. Eng 1–10 (2026) doi:10.1038/s41551-026-01660-4.

15. Zhang, Y. et al. Rotational ultrasound and photoacoustic tomography of the human body. Nat. Biomed. Eng 1–12 (2026) doi:10.1038/s41551-025-01603-5.

16. Malik, B., Terry, R., Wiskin, J. & Lenox, M. Quantitative transmission ultrasound tomography: Imaging and performance characteristics. Medical Physics 45, 3063–3075 (2018).

17. Duric, N. et al. Detection of breast cancer with ultrasound tomography: First results with the Computed Ultrasound Risk Evaluation (CURE) prototype. Medical Physics 34, 773–785 (2007).

18. Wiskin, J., Borup, D. T., Johnson, S. A. & Berggren, M. Non-linear inverse scattering: High resolution quantitative breast tissue tomography. The Journal of the Acoustical Society of America 131, 3802–3813 (2012).

19. Wiskin, J., Malik, B., Borup, D., Pirshafiey, N. & Klock, J. Full wave 3D inverse scattering transmission ultrasound tomography in the presence of high contrast. Scientific reports 10, 20166 (2020).

20. Lucka, F., Pérez-Liva, M., Treeby, B. E. & Cox, B. T. High resolution 3D ultrasonic breast imaging by time-domain full waveform inversion. Inverse Problems 38, 025008 (2022).

21. Yamashita, M. W. et al. Comparison of Mammography and Mammography with Supplemental Whole-Breast US Tomography for Cancer Detection in Patients with Dense Breasts. Radiology 311, e231680 (2024).

22. Van Zelst, J. C. M. & Mann, R. M. Automated Three-dimensional Breast US for Screening: Technique, Artifacts, and Lesion Characterization. RadioGraphics 38, 663–683 (2018).

23. Brem, R. F. et al. Assessing Improvement in Detection of Breast Cancer with Three-dimensional Automated Breast US in Women with Dense Breast Tissue: The SomoInsight Study. Radiology 274, 663–673 (2015).

24. Gilbert, F. J. et al. Comparison of supplemental breast cancer imaging techniques— interim results from the BRAID randomised controlled trial. The Lancet 405, 1935–1944 (2025).

25. Mussetto, I. et al. Breast ultrasound: automated or hand-held? Exploring patients’ experience and preference. Eur Radiol Exp 4, 12 (2020).

26. Hinkelman, L. M., Liu, D., Waag, R. C., Zhu, Q. & Steinberg, B. D. Measurement and correction of ultrasonic pulse distortion produced by the human breast. J. Acoust. Soc. Am. 97, 1958–1969 (1995).

27. Zhang, J., Zhu, Y. & Lediju Bell, M. A. Spatial Coherence-Based Sound Speed Estimation in Plane Wave Ultrasound Imaging. IEEE Transactions on Ultrasonics 73, 57–69 (2026).

28. Park, E.-Y. et al. Fast volumetric ultrasound facilitates high-resolution 3D mapping of tissue compartments. Science Advances 9, eadg8176 (2023).

29. Lu, N., Foiret, J., Guo, Y., Yoon, B. C. & Ferrara, K. W. Improving real-time ultrasound spine imaging with a large-aperture array. Science Advances 11, eadw2601 (2025).

30. Bendjador, H., Deffieux, T. & Tanter, M. The SVD Beamformer: Physical Principles and Application to Ultrafast Adaptive Ultrasound. IEEE Transactions on Medical Imaging 39, 3100–3112 (2020).

31. Littrup, P. J. et al. Multicenter Study of Whole Breast Stiffness Imaging by Ultrasound Tomography (SoftVue) for Characterization of Breast Tissues and Masses. Journal of Clinical Medicine 10, 5528 (2021).

32. Wiskin, J., Malik, B. & Klock, J. Low frequency 3D transmission ultrasound tomography: technical details and clinical implications. Zeitschrift für Medizinische Physik 33, 427–443 (2023).

33. Bae, S., Kim, P. & Song, T. Ultrasonic sector imaging using plane wave synthetic focusing with a convex array transducer. The Journal of the Acoustical Society of America 144, 2627–2644 (2018).

34. Liang, S. & Wang, L. A study of wide unfocused wavefront for convex-array ultrasound imaging. Ultrasonics 134, 107080 (2023).

35. Li, C., Duric, N., Littrup, P. & Huang, L. In vivo Breast Sound-Speed Imaging with Ultrasound Tomography. Ultrasound in Medicine & Biology 35, 1615–1628 (2009).

36. Fedon, C. et al. Fibroglandular tissue distribution in the breast during mammography and tomosynthesis based on breast CT data: A patient-based characterization of the breast parenchyma. Medical Physics 48, 1436–1447 (2021).

37. Duric, N. et al. Breast density measurements with ultrasound tomography: A comparison with film and digital mammography. Medical Physics 40, 013501 (2013).

38. Simson, W. et al. Ultrasound autofocusing: Common midpoint phase error optimization via differentiable beamforming. IEEE transactions on medical imaging 45, 681–692 (2026).

39. Nilsen, C.-I. C. & Holm, S. Wiener beamforming and the coherence factor in ultrasound imaging. IEEE transactions on ultrasonics, ferroelectrics, and frequency control 57, 1329–1346 (2010).

40. Aubry, A. & Derode, A. Multiple scattering of ultrasound in weakly inhomogeneous media: Application to human soft tissues. The Journal of the Acoustical Society of America 129, 225–233 (2011).

41. Wang, X., Ritchie, C. J. & Kim, Y. Elevation direction deconvolution in three-dimensional ultrasound imaging. IEEE Transactions on Medical Imaging 15, 389–394 (1996).

42. Andresen, H., Nikolov, S. I. & Jensen, J. A. Precise time-of-flight calculation for 3-D synthetic aperture focusing. IEEE Transactions on Ultrasonics, Ferroelectrics, and Frequency Control 56, 1880–1887 (2009).

43. Caruso, M. et al. Non-glandular findings on breast ultrasound. Part I: a pictorial review of superficial lesions. J Ultrasound 25, 783–797 (2022).

44. Venta, L. A., Dudiak, C. M., Salomon, C. G. & Flisak, M. E. Sonographic evaluation of the breast. Radiographics 14, 29–50 (1994).

45. Berens, P. CircStat: A MATLAB Toolbox for Circular Statistics. Journal of Statistical Software 31, 1–21 (2009).

46. Chen, Y. et al. Circular statistics vector for improving coherent plane wave compounding image in Fourier domain. Ultrasonics 128, 106856 (2023).

47. Fedorov, A. et al. 3D Slicer as an image computing platform for the Quantitative Imaging Network. Magnetic resonance imaging 30, 1323–1341 (2012).

48. Rodriguez-Molares, A. et al. The Generalized Contrast-to-Noise Ratio: A Formal Definition for Lesion Detectability. IEEE Transactions on Ultrasonics, Ferroelectrics, and Frequency Control 67, 745–759 (2020).

