## Supplementary Table and Figures for "A High-Resolution Pulse-Echo Ultrasound Tomography System for Volumetric Breast Imaging"

* Corresponding author
Katherine W. Ferrara (kwferrar@stanford.edu)


### SUPPLEMENTARY TABLE AND FIGURES

**Supplement Table 1. Summary of participants and ultrasound imaging sessions.**

| No. | Imaging session | Clinical Status | Gel opening (mm) | Breast side | Imaging type | Scan length (mm) | Image for figures |
|---|---|---|---|---|---|---|---|
| 1 | 1 | Healthy | 100 | R | Single frame | N/A | N/A |
| 2 | 1 | Healthy | 100 | R | Single frame | N/A | N/A |
| 3 | 1 | Healthy | 100 | R | Volume | 50 | Fig. 5c (Volunteer 1), Fig. S4 and S5 |
| | 2 | | 110 | R | Volume | 60 | N/A |
| 4 | 1 | Healthy | 90 | R | Volume | 45 | N/A |
| | | | | L | Volume | 45 | N/A |
| | 2 | | 100 | R | Single frame | N/A | Fig. 3c |
| | | | | L | Single frame | N/A | N/A |
| 5 | 1 | Healthy | 110 | R | Volume | 60 | N/A |
| 6 | 1 | Healthy | 130 | R | Volume | 60 | N/A |
| 7 | 1 | Healthy | 100 | R | Volume | 60 | N/A |
| 8 | 1 | Healthy | 100 | R | Volume | 60 | Fig 4f, Fig. 5c (Volunteer 2) |
| | | | | L | Volume | 60 | N/A |
| 9 | 1 | Postsurgical | 100 | R | Volume | 45 | Fig. 6g |

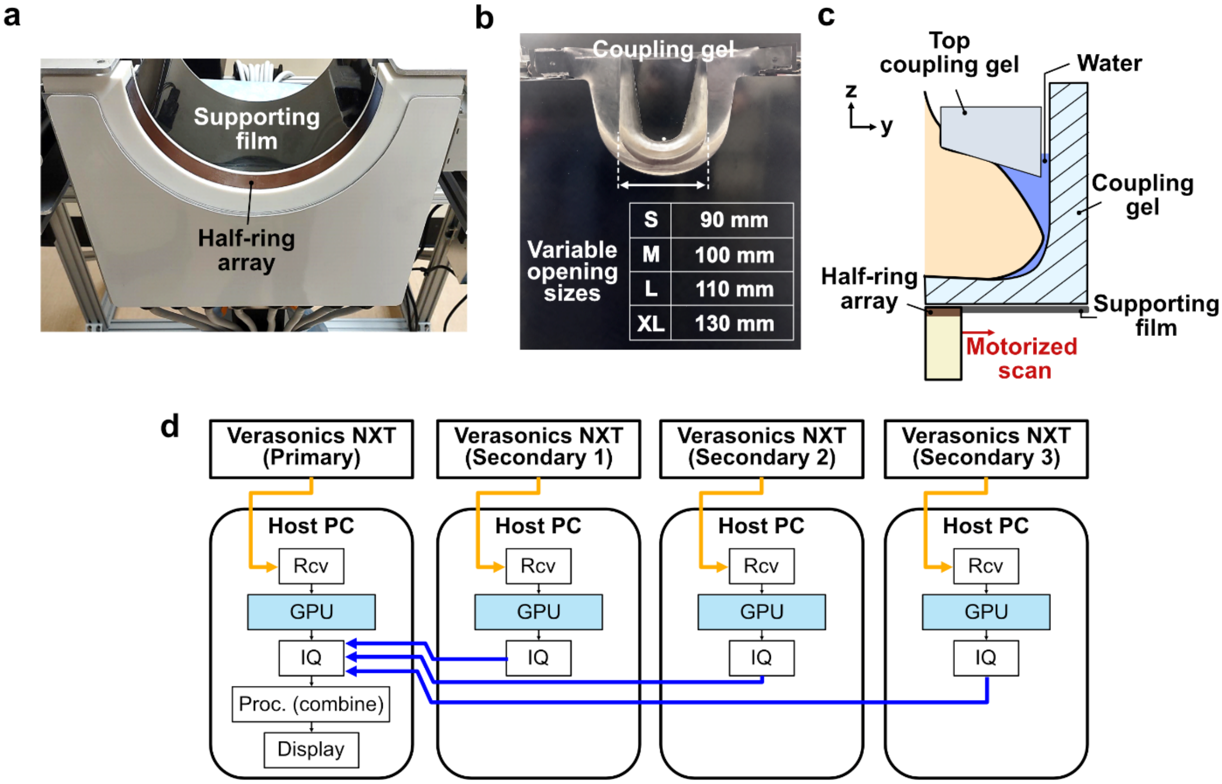


**Supplementary Figure 1. Hardware configuration, acoustic coupling of the automated breast scanner.** (a) Photograph of the half-ring transducer array and supporting film for the coupling assembly. (b) U-shaped coupling gel with available opening widths of 90, 100, 110 and 130 mm, corresponding to sizes S, M, L and XL, respectively. (c) Side-view schematic in the y–z plane showing the breast, upper and U-shaped coupling gels, water-filled space, supporting film, and transducer array. The red arrow indicates motorized array translation along the elevational direction y. (d) Real-time image reconstruction architecture using four synchronized Verasonics Vantage NXT systems. Each host performs GPU-based beamforming, and IQ data are combined on the primary host for real-time image display.

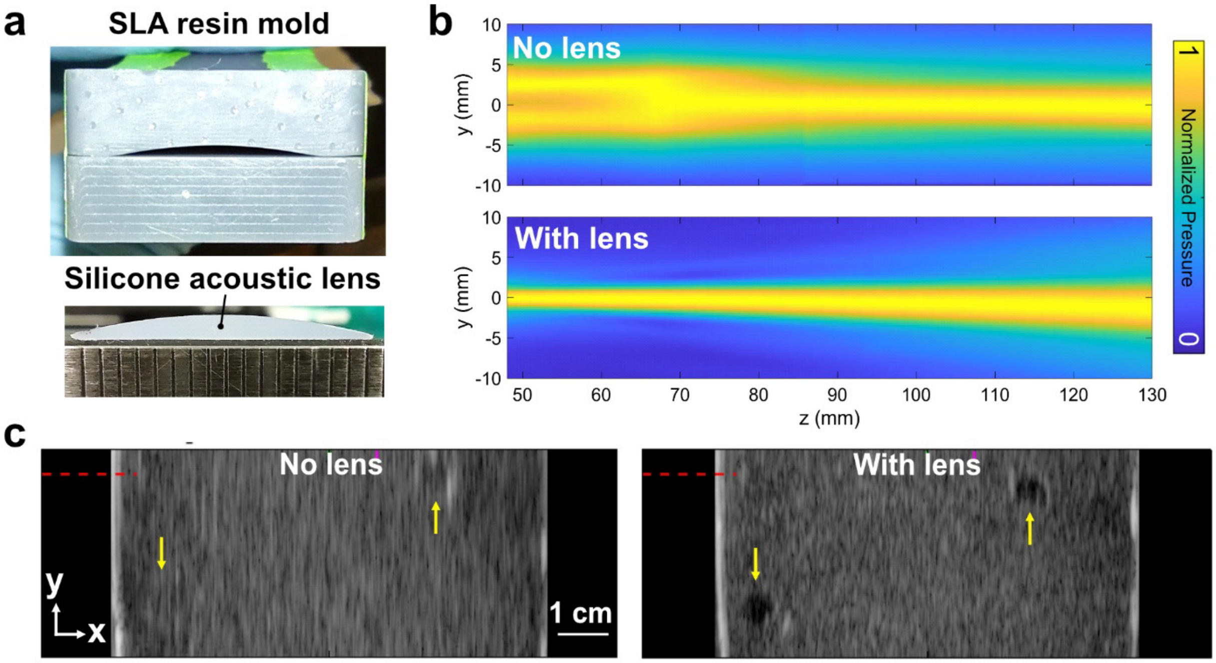



**Supplementary Figure 2. Effect of a silicone acoustic lens on elevational focusing.** (a) Photographs of the stereolithography (SLA) resin mold and the silicone acoustic lens fabricated in-house. (b) Acoustic pressure distributions in the y–z plane, normalized at every depth, without (top) and with (bottom) the lens, showing a narrower beam along the elevational direction (y) with the lens. (c) Reformatted B-mode images in the x–y plane acquired without (left) and with (right) the lens. Yellow arrows indicate small inclusions (<10 mm) that are more clearly delineated with the lens.

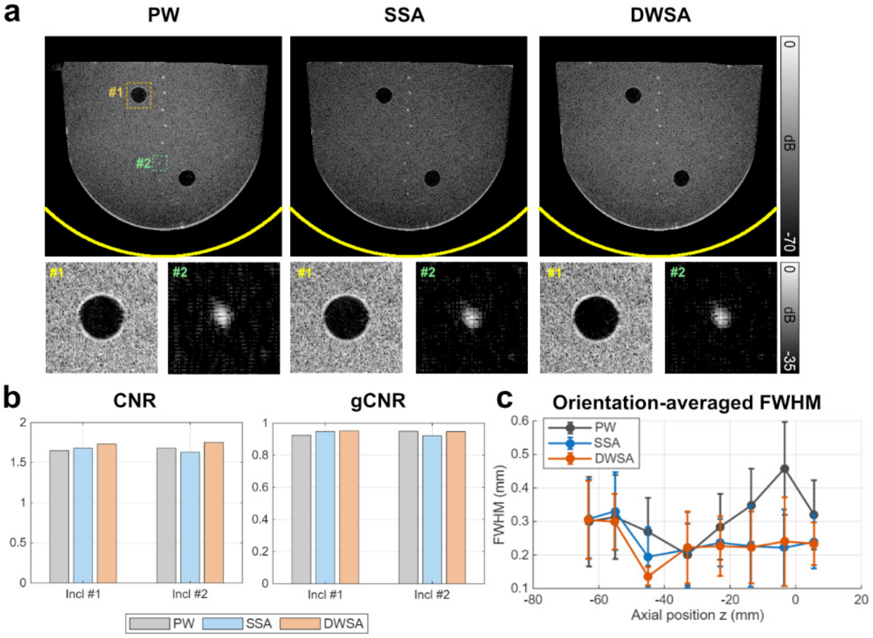



**Supplementary Figure 3. Comparison of ultrasound acquisition sequences in a tissue-mimicking phantom.** (a) B-mode images acquired using plane-wave (PW), single-element synthetic-aperture (SSA), and diverging-wave synthetic-aperture (DWSA) imaging and reconstructed using delay-and-sum beamforming. Magnified views show an anechoic inclusion (yellow box, #1) and a wire target (green box, #2). (b) Contrast-to-noise ratio (CNR) and generalized contrast-to-noise ratio (gCNR) for the two anechoic inclusions. (c) Orientation-averaged full width at half maximum (FWHM) of the point-spread functions at eight wire targets, plotted against axial position z.

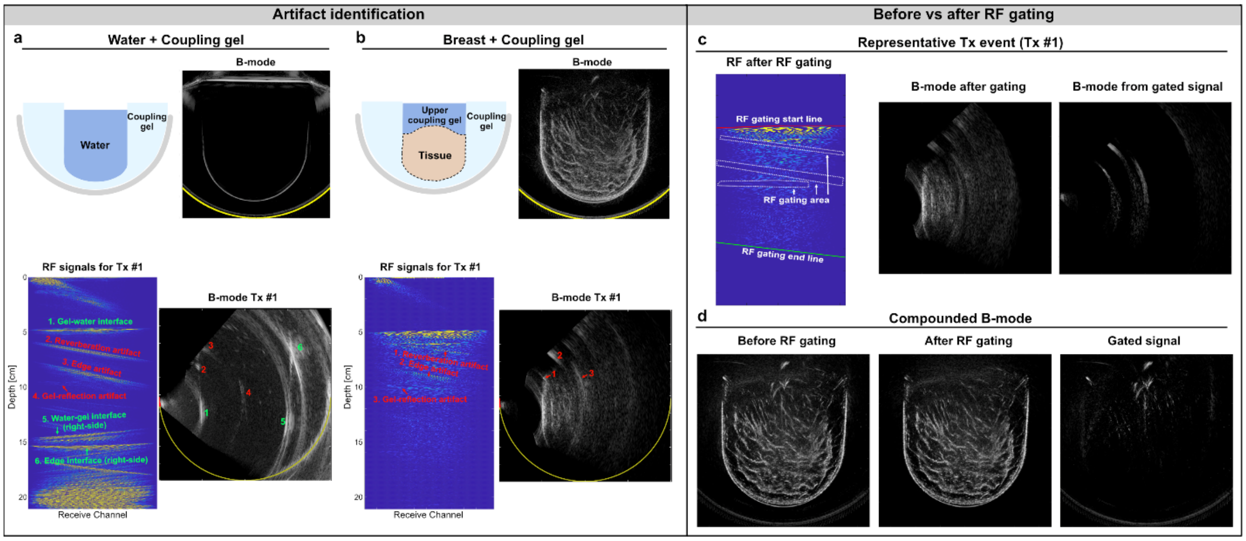


**Supplementary Figure 4. Identification and suppression of coupling-related artifacts by RF masking.** (a, b) Coupling configurations, compounded B-mode images, and representative single-transmit radiofrequency (RF) data with corresponding B-mode reconstructions for the water-filled control (a) and in vivo breast imaging (b). Numbered labels identify corresponding interface echoes and artifact features in the RF data and B-mode images. (c) RF data after masking for a representative transmit event, with gating boundaries and the localized masking region indicated. Corresponding B-mode images reconstructed from the retained and removed RF components are shown alongside. (d) Compounded B-mode images before and after RF masking, together with the image reconstructed from the removed RF components.

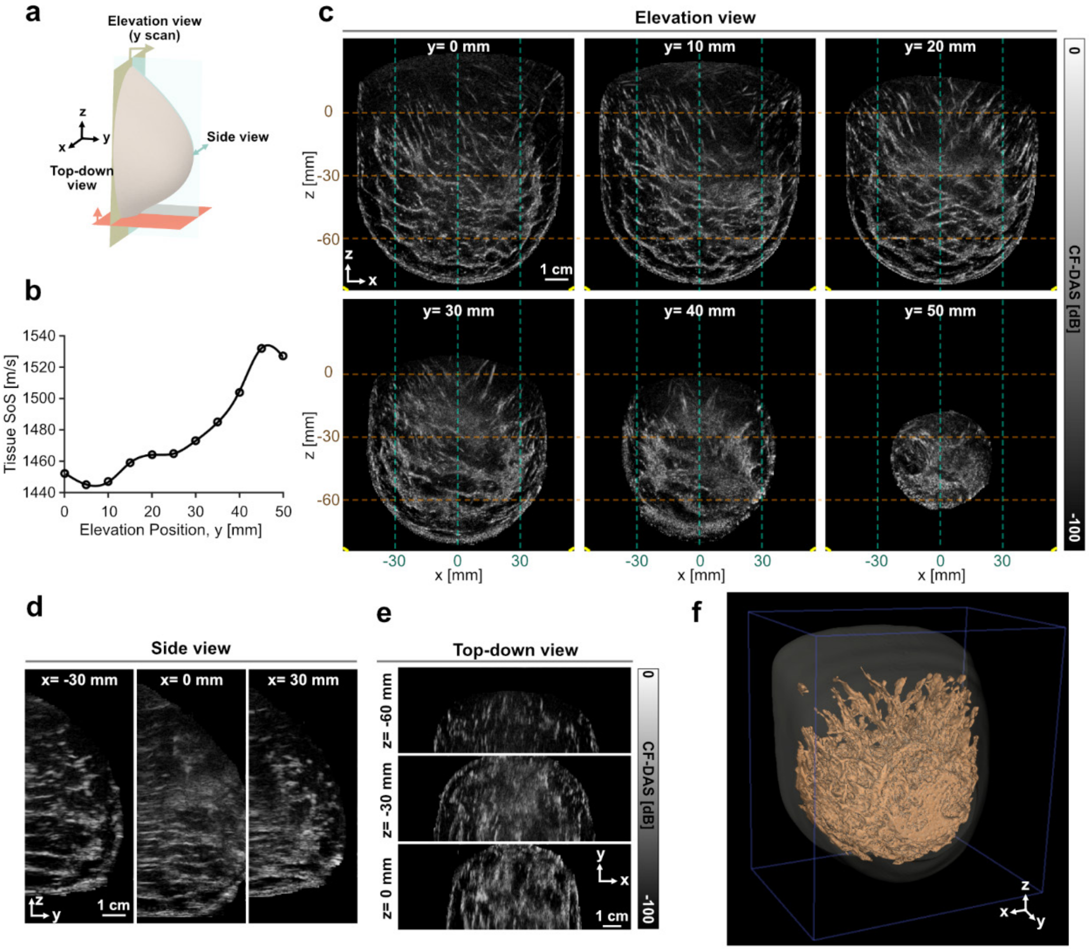


**Supplementary Figure 5. Volumetric breast visualization in a healthy participant using automated elevational scanning.** (a) Schematic illustrating the elevational scan direction and the orthogonal viewing planes. (b) Tissue sound speed estimated at 11 selected elevational positions and interpolated across the scan, with values ranging from 1,445 to 1,532 m/s. Markers indicate the estimated values, and the solid line shows the interpolated profile. (c) Representative cross-sectional B-mode images displayed at 10-mm elevational intervals over the 50-mm scan range. Cyan and orange dashed lines indicate the locations of the reformatted views shown in (d) and (e), respectively. (d) Orthogonal side views at $x = -30$, 0 and 30 mm. (e) Top-down views at $z = -60$, $-30$ and 0 mm. (f) Three-dimensional rendering showing the spatial distribution of segmented internal echogenic structures within the translucent breast envelope.
